# Cohesin and Condensin fine-tune RNA polymerase II dynamics to maintain transcriptional homeostasis in budding yeast

**DOI:** 10.64898/2026.12.11.773370

**Authors:** Chandra Shekhar Misra, Shalini Aricthota, Craig L Peterson

**Affiliations:** Program in Molecular Medicine, University of Massachusetts Chan Medical School, Worcester, MA, USA

**Keywords:** Cohesin, Condensin, RNA polymerase II, NET-seq, RNA-seq, budding yeast, Pausing index

## Abstract

Cohesin and Condensin are essential protein complexes involved in organizing chromosome architecture and regulating cell cycle dynamics. Beyond these canonical roles, both complexes have been implicated in the regulation of gene expression, but the extent to which they impact transcription is not yet clear. In this study, we probed how the inducible degradation of the cohesin subunit, Scc1, or the condensin subunit, Brn1, impacts both steady state RNA pools and nascent RNA transcription during synchronized cell-cycle progression in budding yeast. RNA-seq analyses showed that depletion of cohesin led to mis-regulation of nearly 2000 yeast genes throughout the cell cycle, while depletion of condensin resulted in few changes. Native elongation transcript sequencing (NET-seq) identified a set of ∼1000 yeast genes where levels of nascent transcription were impacted by cohesin depletion, but the majority of these alterations were not reflected in the steady state RNA pools. In addition, the depletion of cohesin or condensin did not disrupt transcriptional dosage buffering of early replicating genes in S-phase. In the case of cohesin depletion, we also observed a widespread decrease in promoter-proximal pausing of RNAPII across the cell cycle; on the other hand, condensin depletion mainly caused a shift towards increased RNAPII pausing. Overall, these findings indicate that cohesin and condensin have distinct impacts on the transcriptome, with cohesin playing a more dominant role in fine-tuning RNAPII dynamics.

## Introduction

Structural maintenance of chromosome (SMC) complexes are evolutionarily conserved ring shaped ATPases that organize chromosome structure and regulate cell-cycle dynamics (Hirano 2006; Uhlmann 2016; Hoencamp and Rowland 2023). The major SMC complexes are cohesin and condensin which consist of two similar SMC subunits bridged by a kleisin subunit. Despite significant structural similarity, they perform distinct functions. Budding yeast cohesin, whose kleisin subunit is Scc1/Mcd1 (Rad21 in metazoans), is required for sister chromatid cohesion from S-phase through anaphase, thereby ensuring accurate segregation of replicated chromosomes (Michaelis et al. 1997; Nasmyth and Haering 2009; Rittenhouse and Dowen 2024). On the other hand, yeast condensin, whose kleisin subunit is Brn1 (Cap-H/H2 in metazoans) drives the compaction of chromosomes during mitosis and meiosis (Hirano and Mitchison 1994; Hirano 2012; Uhlmann 2016; Merkenschlager and Nora 2016). Notably, cohesin and condensin are both bound to chromosomes during interphase cells, with additional loading of cohesin complexes behind DNA replication forks.

A transcriptional role for cohesin has been extensively studied since the discovery that vertebrate cohesin co-localizes with CCCTC-binding factor (CTCF) factor at the boundaries between topological associated domains (TADs), which play roles in the spatial organization of transcriptional regulatory elements. Cohesin facilitates TAD formation by an ATP-dependent loop extrusion mechanism (Wendt et al. 2008; Rao et al. 2014; Dixon et al. 2012). Surprisingly, inactivation of vertebrate cohesion leads to modest changes in steady state gene expression (Zuin et al. 2014). In budding yeast, where CTCF is absent, cohesion accumulates at convergent gene boundaries and at centromeres, where its occupancy at intergenic regions is linked to transcription termination (Lengronne et al. 2004; Glynn et al. 2004). Cohesin and it’s loader, Nipbl, have also been found to interact with the mediator complex physically linking enhancers to core promoters via DNA looping (Kagey et al. 2010). Several studies have found that inactivation of cohesin causes dysregulation of ∼10-20% of the yeast transcriptome, with nearly equal numbers of up- and down-regulated genes.

Studies on a role for condensin in transcription has largely focused on mitotic gene silencing where chromosome compaction during M-phase is believed to globally repress transcription by limiting polymerase access (Sutani et al. 1999). In addition, a specialized condensin complex regulates sex chromosome dosage compensation in *C. elegans* hermaphrodites by repressing transcription on one of the two X chromosomes by ∼2-fold. In budding yeast, condensin localizes to a subset of highly transcribed genes, such as transfer RNA genes, where it contributes to the clustering of these loci into transcription factories and promotes efficient recycling of RNAPIII (Haeusler et al. 2008; Iwasaki et al. 2015). Loss of condensin in interphase cells disrupts the organization of these gene clusters and leads to defective gene expression in regulatory regions. In contrast to tRNA genes, several studies have shown a very limited impact of condensin on yeast protein coding gene expression.

Although condensin and cohesin have both been implicated in gene expression, studies in yeast have primarily focused on changes in steady state RNA levels in cells synchronized in G1 or G2/M phase (Kim et al. 2026). Here, we combine the analysis of steady state RNA (RNA-seq) and nascent transcript levels (NET-seq) to systematically investigate the effect of cohesin (Scc1) and condensin (Brn1) depletion on budding yeast transcription as cells progress from G1, through a synchronous S phase, to G2/M. We find that cohesin depletion has a moderate impact on both steady state and nascent transcript levels throughout the cell cycle, whereas inactivation of condensin has almost no impact. Furthermore, cohesin appears to regulate different gene pathways as cells proceed through the cell cycle. Surprisingly, the overlap between nascent transcripts and steady state RNA levels shows poor overlap, indicating that RNA-seq analyses for cohesin loss may primarily report on indirect impacts on the transcriptome. Analysis of nascent transcripts facilitated quantification of RNAPII gene body distributions, and we find that cohesin and condensin have distinct but opposite effects on RNA polymerase II dynamics -- cohesin loss predominantly reduces promoter-proximal pausing, whereas condensin loss increases promoter-proximal pausing. Together, our findings suggest a moderate role for cohesin in yeast gene expression throughout the cell cycle, and both cohesion and condensin complexes have global impacts on RNAPII dynamics during the transcription cycle.

## Results

### Cohesin and Condensin have different impacts on gene expression

To investigate transcriptional roles for yeast cohesion and condensin, we employed yeast strains in which the kleisin subunits, Scc1 or Brn1, contained engineered TEV protease recognition sites (Clift et al. 2009; Cuylen et al. 2011). Cells were arrested in G1 phase by addition of alpha-factor mating pheromone, then galactose was added to the media for 1.5 hours during G1 arrest to induce expression of TEV protease, leading to rapid degradation of Scc1 or Brn1 (Figure 1A-C). Cells were then released synchronously into S phase, collecting samples every 10 minutes for RNA isolation. Cell cycle positions were determined by observing cell morphology, FACS analysis, and monitoring cell cycle regulated transcripts (Supplemental Figure 1, 2). RNA was then processed for RNA-seq, using *S. pombe* cells for spike-in controls, and differential gene expression analysis was performed using a spike-in normalised count matrix. Upon depletion of Scc1 (cohesin), we observed a substantial number of differentially expressed genes (DEGs), both in G1 arrested cells and at each timepoint following release (Fig.1D, F, Supplemental Figure 3). Notably, ∼1000 genes were differentially regulated in G1, early S phase (20-30’), and G2/M (70-90’), and ∼600 genes in mid- to late-S phase (40-60’). The number of up-regulated genes substantially outnumber down-regulated genes across the cell cycle, suggesting that cohesin inhibits gene expression, at least at the level of steady state RNA. In contrast, degradation of Brn1 (condensin) produced minimal changes in the steady-state RNA across all the time points, with < 20 genes mis-regulated at any one time point (Figure 1E,G, Supplemental Figure 4).

**Figure 1.**
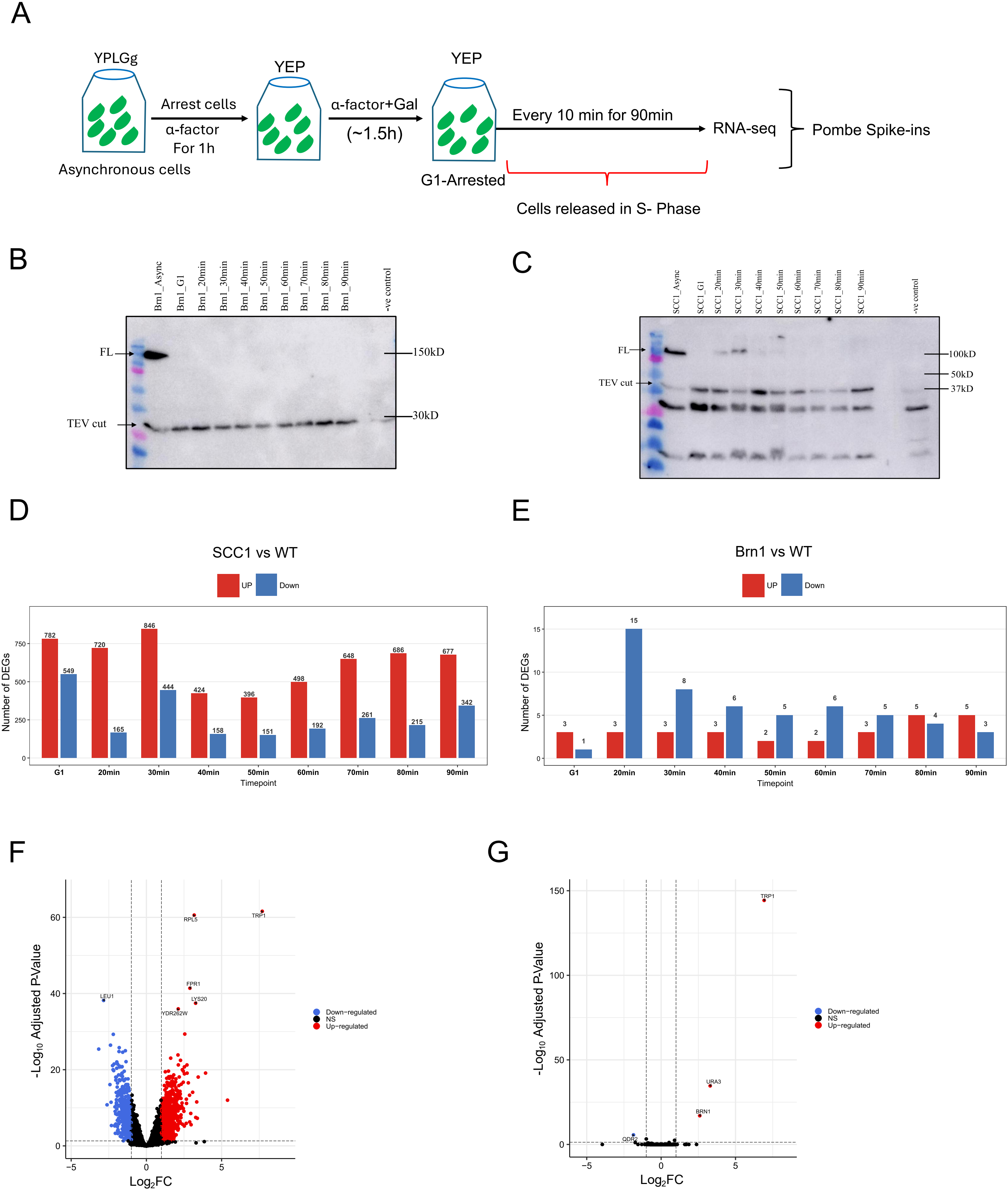
Acute depletion of cohesin and condensin produces distinct effects on steady-state gene expression in budding yeast. (A) Schematic representation of the experimental design used for RNA-seq upon cohesin and condensin depletion during cell-cycle progression. Cells were arrested in G1 with α-factor, treated with galactose to induce cleavage, and released into S-phase, with samples collected at the indicated time points for RNA-seq. Schizosaccharomyces pombe spike-ins were used for normalization. (B) Western blot validation of full-length Brn1 during asynchronous growth and after cleavage upon galactose addition at G1 arrest and following release into S-phase. Protein samples were collected at the indicated time points and analyzed by western blot using an anti-HA antibody. FL indicates full-length protein and TEV cut indicates the cleavage product. (C) Western blot validation of full-length Scc1 during asynchronous growth and after cleavage upon galactose addition at G1 arrest and following release into S-phase. Protein samples were collected at the indicated time points and analyzed by western blot using an anti-HA antibody. FL indicates full-length protein and TEV cut indicates the cleavage product. (D) Number of differentially expressed genes upon cohesin (SCC1) depletion across the cell cycle. Differential gene expression analysis was performed using RNA-seq data with edgeR. Significant differentially expressed genes were defined as FDR < 0.05 and |log2FC| > 1. Red bars indicate upregulated genes and blue bars indicate downregulated genes. Numbers above the bars indicate the number of differentially expressed genes at each time point. (E) Number of differentially expressed genes upon condensin (BRN1) depletion across the cell cycle. Differential gene expression analysis was performed using RNA-seq data with edgeR. Significant differentially expressed genes were defined as FDR < 0.05 and |log2FC| > 1. Red bars indicate upregulated genes and blue bars indicate downregulated genes. Numbers above the bars indicate the number of differentially expressed genes at each time point. (F–G) Representative volcano plots (G1-arrested cells) showing differential gene expression following SCC1 (F) and BRN1 (G) depletion relative to the respective wild-type controls. Each point represents an individual gene. Significantly upregulated genes are shown in red, significantly downregulated genes in blue, and non-significant genes in black. Differentially expressed genes were defined using the same criteria as in (D). Selected genes are labeled.

As cells progress from G1 through S phase, cohesin rings are recruited to newly replicated DNA to ensure that sister chromatids remain associated until anaphase. Consequently, we anticipated that transcriptional roles for cohesin might change between G1 and S phase timepoints. To investigate this possibility, we determined which DEGs were common to all timepoints (general role for cohesin) and which DEGs were unique to different cell cycle positions (Figure 2A). Over 400 genes were mis-regulated across all timepoints, and the upregulated genes in this group showed a significant overrepresentation of gene ontology biological process terms related to general metabolism, transport, and stress responses while the downregulated genes were enriched for biological processes involved in DNA metabolic processes and cell cycle (Fig. 2C). DEGs unique to different timepoints were also apparent, with nearly 300 genes mis-regulated only in G1 and ∼250 genes mis-regulated in early S phase (30’; Fig. 2A). Interestingly, genes involved in ribosome biogenesis were up-regulated in the G1-specific DEGs but downregulated in the early S phase-specific DEGs (Fig. 2D). Notably, mis-regulation of genes associated with ribosome biosynthesis has previously been reported as a common feature of cohesin inactivation in budding yeast (Mattingly et al. 2022; Maya-Miles et al. 2019).

**Figure 2.**
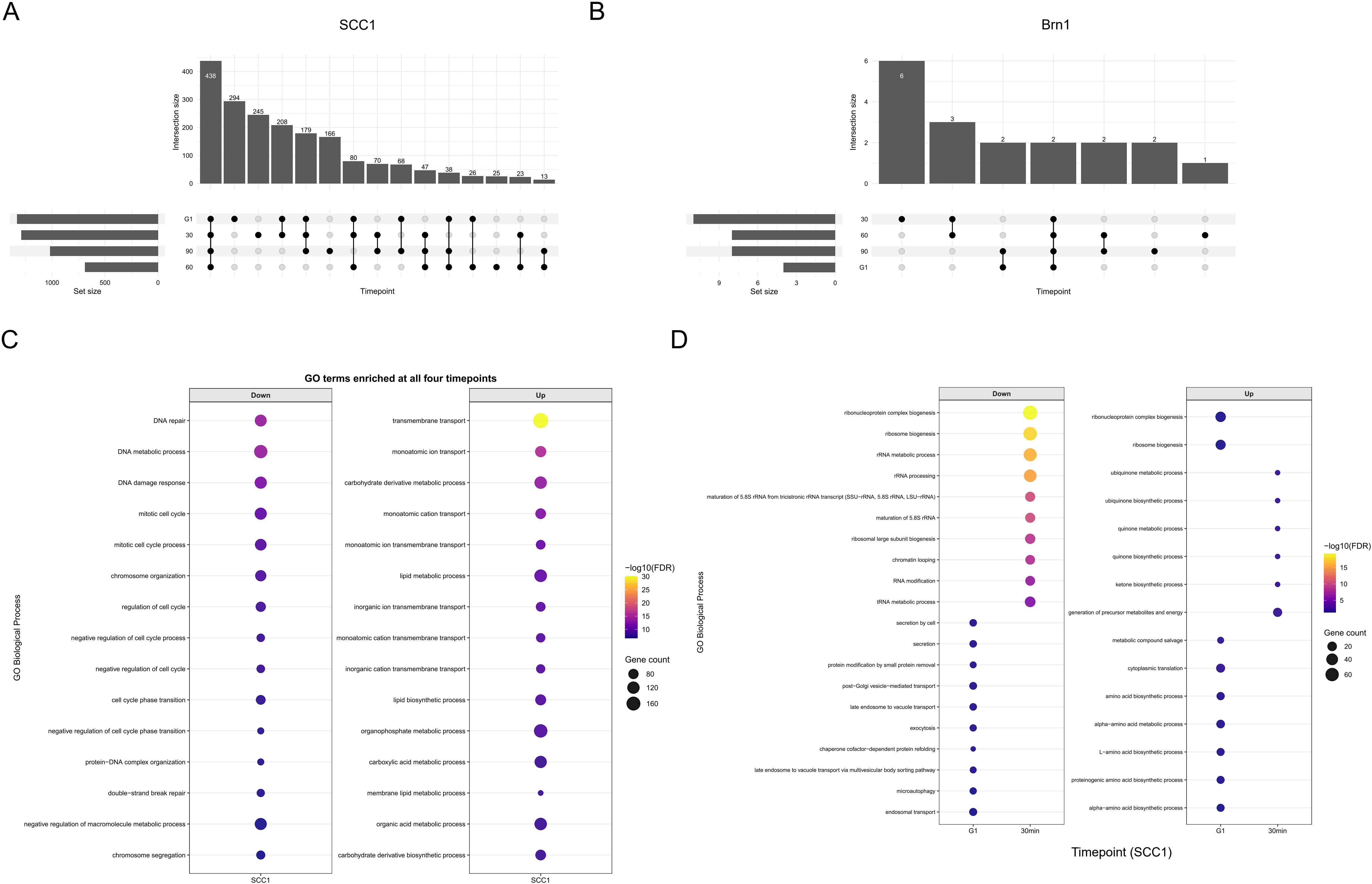
Gene ontology analysis of differentially expressed genes following cohesin and condensin depletion. (A–B) UpSet plots showing intersections of RNA-seq differentially expressed genes following SCC1 (A) and BRN1 (B) depletion at G1 arrest and 30, 60, and 90 min after release. Horizontal bars indicate the total number of differentially expressed genes at each time point; vertical bars indicate intersection sizes. (C) Gene Ontology (GO) biological process enrichment among SCC1-responsive genes for terms enriched at all four time points. Downregulated and upregulated genes are shown separately. Dot size represents gene count and color represents −log10(FDR). (D) GO biological process enrichment for time-point-specific upregulated and downregulated genes following SCC1 depletion at G1 arrest and 30 min after release. Dot size represents gene count and color represents −log10(FDR).

To see whether the changes in steady state RNA abundance that we saw following Scc1 depletion were actually reflected at the level of nascent transcription, we performed NET-seq on cells synchronized in G1 in galactose-containing media and subsequently released into the cell cycle, collecting samples at G1, 30, 60, and 90 minutes post-release (Fig 3A). *S. pombe* spike ins were added for library normalization. Although cohesin depletion impacted nascent transcript reads to a much greater degree than condensin depletion, the effect was nearly 10-fold less than that detected by RNA-seq analyses (Fig. 3B–E). Interestingly, only ∼20% of mis-regulated genes identified by RNA-seq analyses were also altered in the NET-seq datasets, indicating that RNA-seq analyses may be dominated by post-transcriptional effects. Genes whose expression was altered in both Net-Seq and RNA-seq datasets were enriched in both transport and biosynthetic processes, with significant enrichments occurring within the timepoints following G1 release (Figure 3F). Together these results suggest that changes in steady state RNA abundance following cohesin depletion are not generally accompanied by corresponding changes in nascent transcription.

**Figure 3.**
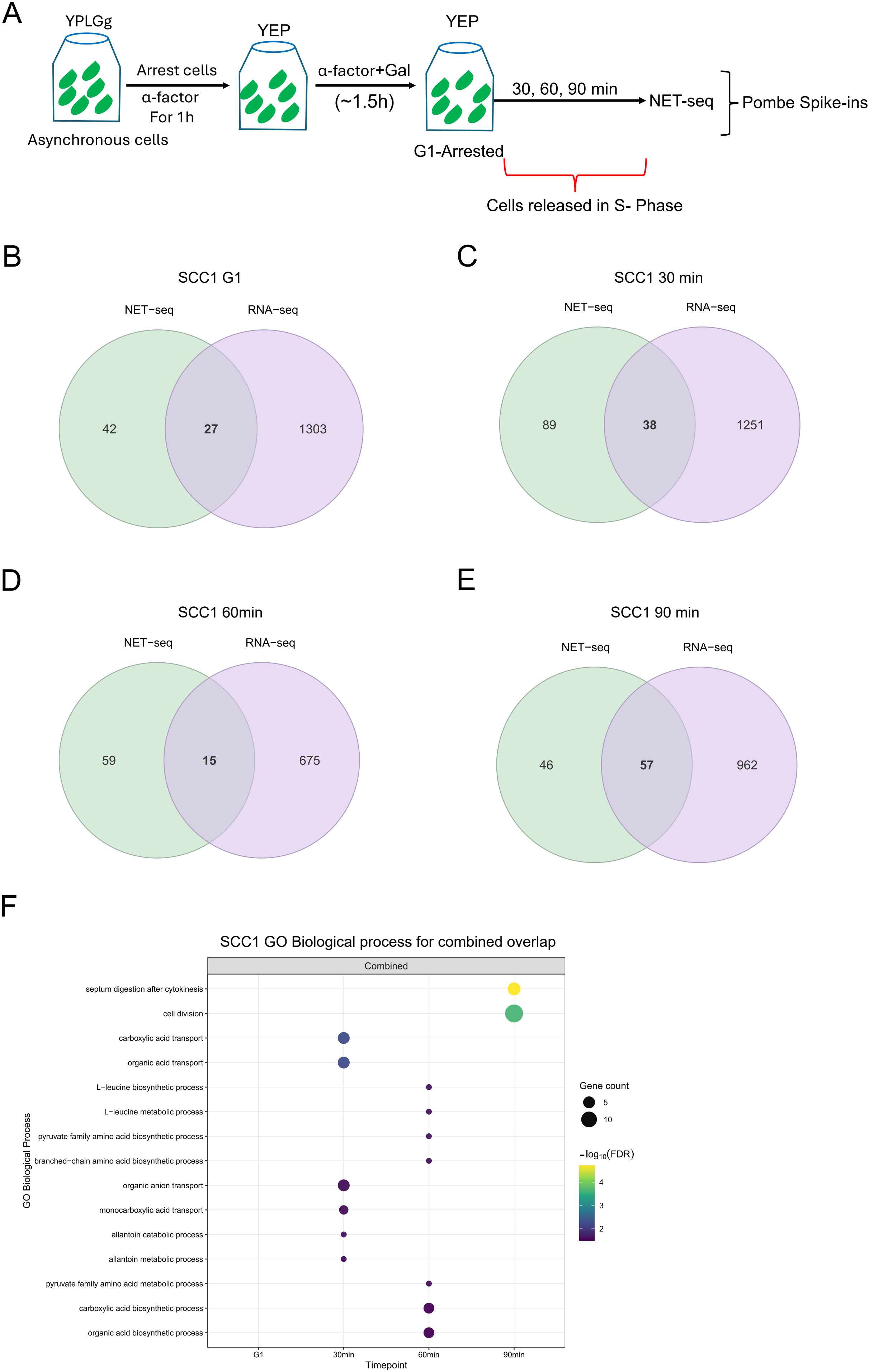
Overlap between nascent transcription and steady-state RNA changes following cohesin depletion. (A) Schematic representation of the experimental design used for NET-seq upon cohesin and condensin depletion. Cells were arrested in G1 with α-factor, treated with galactose to induce cleavage, and released into S-phase. Samples were collected at G1, 30, 60, and 90 min after release, with S. pombe spike-ins used for normalization. (B–E) Venn diagrams showing the overlap between genes with altered NET-seq signal and differentially expressed genes identified by RNA-seq following SCC1 depletion at G1 arrest (A), 30 min (B), 60 min (C), and 90 min (D) after release. Genes were selected using |log2FC| ≥ 1 for both RNA-seq and NET-seq and FDR < 0.05 for RNA-seq. (F) GO biological process enrichment of genes showing changes in the overlap between NET-seq and RNA-seq following SCC1 depletion at the indicated time points. Upregulated and downregulated gene overlaps are combined. Dot size represents gene count and color represents −log10(FDR).

Genomic binding sites for Scc1 have been reported by several groups, showing enrichment between convergent genes that form the basis for small chromatin loops that are established during S phase and persist through G2/M (Costantino et al. 2020). We integrated our RNA-seq differential gene expression data with published Scc1 ChIP-seq data from wild-type cells progressing through a synchronized cell cycle (Costantino et al. 2020). We selected three time points -- a30, 60, and 90 minutes post G1 release, and computed per-gene cohesin occupancy by normalizing ChIP-seq signal against a wild-type asynchronous cells using a log2 ratio approach. High occupancy cohesin genes were ranked as those in the top 20% of Scc1p signal at each timepoint. Note that this analysis did not bias towards cohesion associated regions (CARs) between convergent genes. We then tested if upregulated and downregulated DEGs were preferentially enriched in this high-cohesin gene-set compared to background genes. The analysis showed that in early S phase (30’), both upregulated and downregulated DEGs showed a statistically significant increase in high Scc1p occupancy, compared to non-differentially expressed, background genes (Figure 4A). Interestingly, this increase was specific to early S phase, with the late S phase (60’) or G2/M (90’) timepoints not reaching statistical significance (Fig. 4A). To further validate this result without relying on the 20% threshold, we compared the full distribution of Scc1p signal across different categories of differential expression. Our analysis revealed that both upregulated and downregulated genes in early S phase had significantly higher cohesin occupancy distributions than non-differentially background expressed genes (Figure 4B). Downregulated genes showed a particularly consistent signal shift. This continuous-signal analysis confirmed that the enrichment seen in the threshold-based test reflects a real shift in cohesin occupancy among mis-regulated genes, not just an artifact of the 20%-cutoff we chose. These results suggest that genes mis-regulated by Scc1 depletion in early S phase are enriched in direct targets.

**Figure 4:**
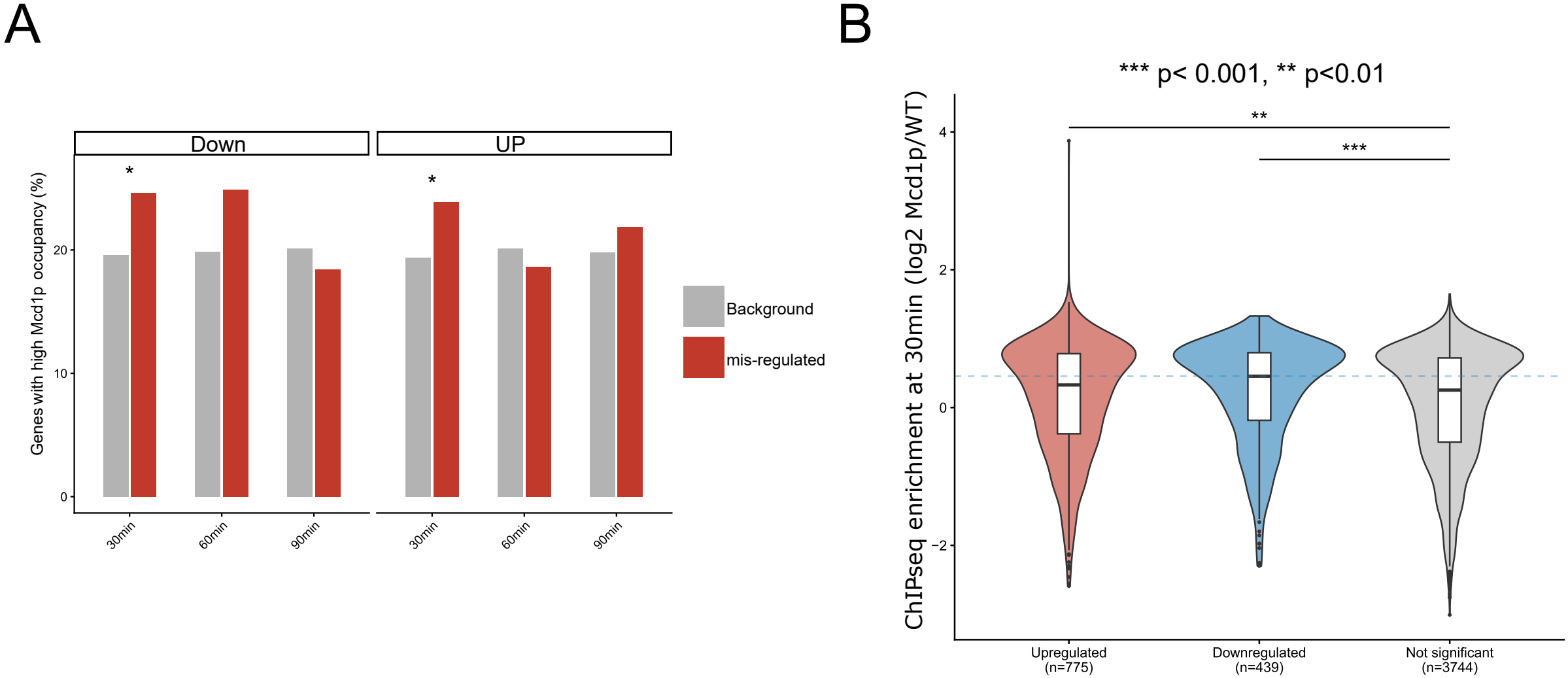
Analysis of Mcd1p ChIP-seq data (Costantino et al., 2020) to assess cohesin occupancy across genes differentially expressed following SCC1 depletion, as identified by RNA-seq. (A) Bar chart showing the enrichment of genes with high Mcd1p/Scc1 occupancy among genes that are upregulated or downregulated following cohesin depletion (GSE151416; Costantino et al., 2020). High occupancy was defined as the top 20% of genes ranked by mean gene-body Mcd1p ChIP-seq signal at each time point. The percentage of genes exhibiting high Mcd1p occupancy is shown for misregulated genes and the corresponding background gene population at 30, 60, and 90 min after release from G1 arrest. Upregulated and downregulated differentially expressed genes were analyzed separately using RNA-seq. Asterisks indicate significant enrichment assessed using Fisher’s exact test with Benjamini–Hochberg correction within each direction (*P < 0.05, adjusted). (B) Distribution of Mcd1p ChIP-seq enrichment at 30 min among genes classified according to their RNA-seq differential expression upon SCC1 depletion. Genes were divided into upregulated (n = 775), downregulated (n = 439), and non-significant (n = 3,744) groups. Violin plots show the distribution of mean gene-body Mcd1p enrichment, expressed as log2(Mcd1p/WT), with internal box plots indicating the median and interquartile range. The blue dashed line shows the median of the downregulated genes. Statistical significance was assessed using Wilcoxon rank-sum tests comparing each misregulated group with the non-significant group (**P < 0.01 and ***P < 0.001).

### Condensin and Cohesin do not disrupt gene dosage transcriptional buffering

Eukaryotes have conserved a process in which newly replicated genes are transcriptionally repressed ∼2-fold in early S phase, ensuring that transient changes in gene product dosage do not disrupt cellular fitness (Voichek et al. 2016; Yunger et al. 2010; Padovan-Merhar et al. 2015; Bar-Ziv et al. 2016). The mechanism for gene dosage buffering is unknown in any organism, though factors involved are likely to be associated with the replication fork or with newly assembled chromatin. The loading of additional cohesin complexes onto newly replicated chromatin suggests an attractive model for a role in transcriptional buffering. Similarly, parallels between S-phase dosage buffering and sex chromosome compensation in *C. elegans* suggest a potential role for condensin. To investigate the impact of cohesin or condensin depletion on S phase dosage buffering, 400 early gene expression levels at each release time point were log2-normalized to their G1 levels to determine the relative increase in expression following release (Topal et al. 2019; Voichek et al. 2018, 2016). This analysis was performed for both RNA-seq and NET-seq datasets. As expected, wildtype cells showed little change in early gene expression, even though early genes had doubled in copy number by the 30’ timepoint (Figure 5A, C). Likewise, depletion of either cohesin or condensin did not lead to increased expression from early replicating genes in S-phase, indicating that gene dosage buffering remains intact (Figure 4A, C). As an additional means to deplete cohesin at replication forks, we used an anchor away strategy to deplete Eco1, which is an acetyltransferase that acetylates Smc3 during S phase to lock cohesin rings around newly replicated sister chromatids. We performed RNA-seq on G1-arrested cells treated with or without rapamycin and collected samples across synchronous S-phase time points. We found that disrupting replication-coupled cohesion establishment did not increase transcription from early replicating genes, ruling out a role for Eco1 in gene dosage buffering (Fig. 5B). Thus, neither cohesin nor condensin appear to play a role in gene dosage buffering during S phase.

**Figure 5.**
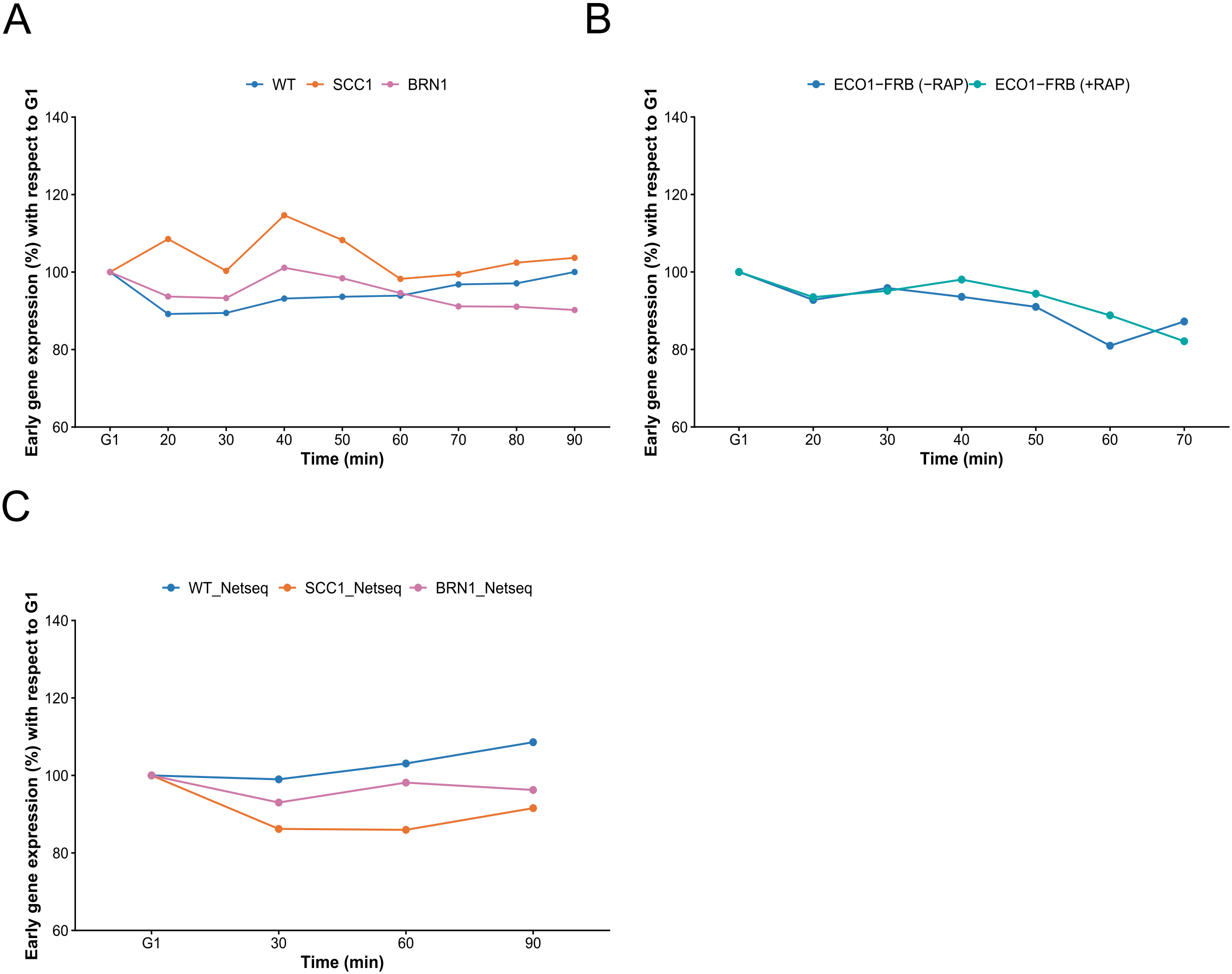
Cohesin and condensin depletion do not impact transcriptional buffering during DNA replication. (A) Genome-wide transcriptional buffering analysis using RNA-seq following cohesin or condensin depletion. The y-axis represents gene expression at early-replicating regions expressed as a percentage relative to G1 arrest, and the x-axis shows the indicated time points following release from G1 arrest for SCC1-depleted, BRN1-depleted and wild-type cells. Values were normalized to the G1-arrested condition, which was set to 100%. (B) Genome-wide transcriptional buffering analysis using RNA-seq in ECO1-FRB cells in the absence (−RAP) or presence (+RAP) of rapamycin. The signal ratio and normalization are as described in (A). (C) Genome-wide transcriptional buffering analysis using NET-seq following SCC1 or BRN1 depletion and in wild-type cells at G1 arrest and 30, 60, and 90 min after release. The signal ratio and normalization are as described in (A).

### Condensin and Cohesin have opposite impacts on RNAPII pausing

Next, we performed metagene analyses to analyze RNAPII distributions, normalizing RNAPII occupancy levels to the individual gene expression levels and plotted these values throughout ∼5200 genes for the 30’ and 60’ timepoints post-G1 release (Figure 6C,D, G,H). This analysis indicated that both condensin and cohesin influence the distribution of RNAPII over gene bodies – loss of cohesin led to small increases in RNAPII, while depletion of condensin led to small decreases. These changes suggest alterations in promoter-proximal RNAPII pausing. The Pausing Index (PI) was calculated based on the spike-in normalised NET-seq data, where the PI is defined as the ratio of RNAPII read density at the 5’-end in a TSS proximal window to the read density across the gene body, calculated individually for each protein coding gene. Using the PI data, we plotted cumulative distribution function plots (CDF) of normalised RNAPII occupancy which showed that depletion of cohesin (Scc1) resulted in a small, genome-wide decrease in the promoter-pausing index. In contrast, depletion of condensin (Brn1) produced a genome wide increase in the promoter-proximal pausing index (Figure 6 E-F, I-J). Similar results were also observed at genes for noncoding Cryptic Unstable Transcripts (CUTs) and Stable Unannotated Transcripts (SUTs) (Supplemental Fig. 6).

**Figure 6.**
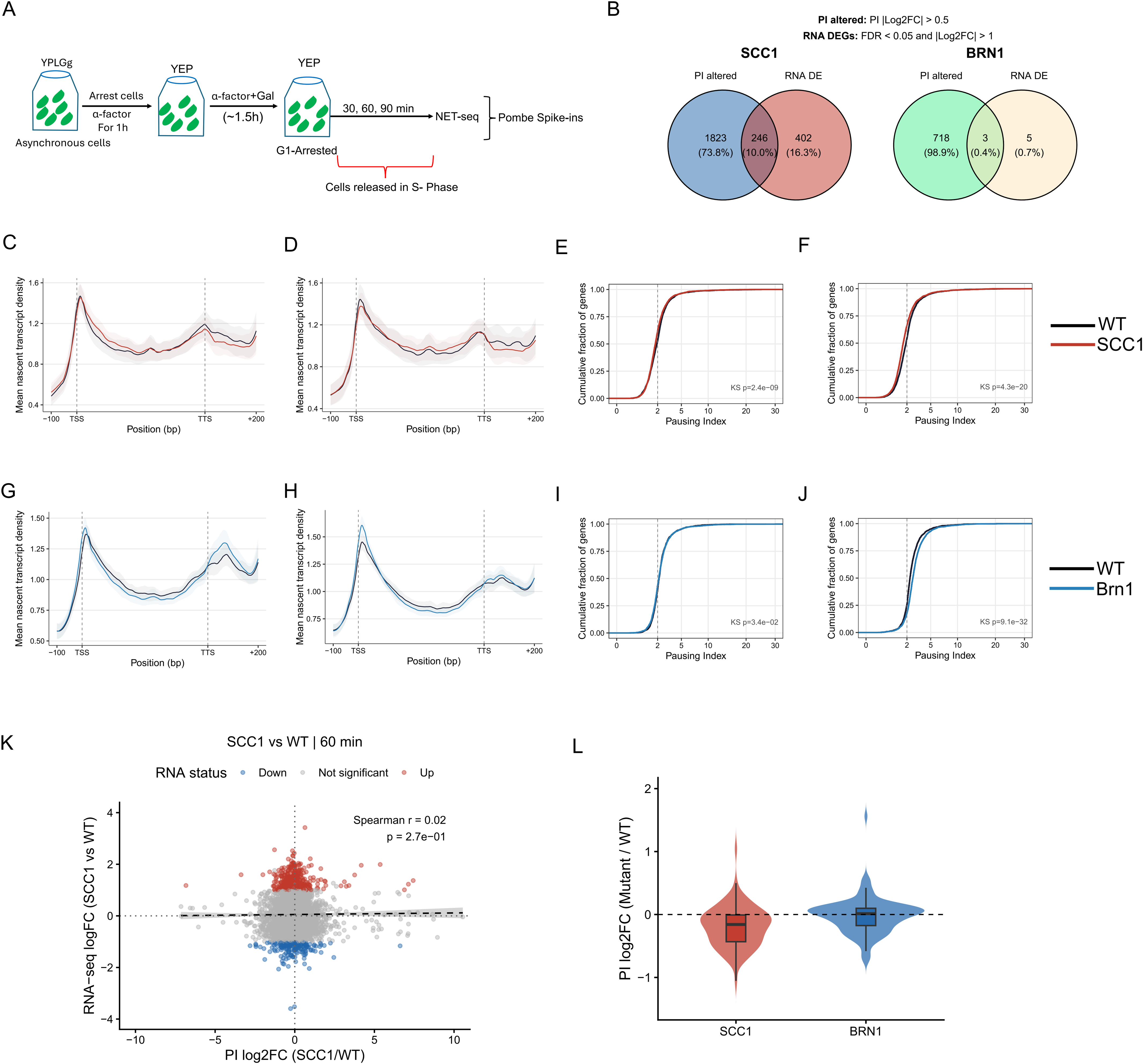
Cohesin and condensin differentially alter RNA polymerase II promoter-proximal pausing. (A) Schematic representation of the experimental design used for NET-seq upon cohesin and condensin depletion. Cells were arrested in G1 with α-factor, treated with galactose to induce cleavage, and released into S-phase. Samples were collected at G1, 30, 60, and 90 min after release, with S. pombe spike-ins used for normalization. (B) Overlap between genes with altered pausing index (PI) and genes undergoing differential gene expression analyzed with RNA-seq following SCC1 and BRN1 depletion at 60 min after release from G1 arrest. Genes were classified as PI-altered using the indicated PI log2FC threshold of 0.5, whereas RNA-seq differentially expressed genes were defined as FDR < 0.05 and |RNA log2FC| > 1. (C–D) Genome-wide metagene profiles of nascent transcription following SCC1 depletion relative to its wild-type at 30 min (C) and 60 min (D) after release from G1 arrest. Mean nascent transcript density is plotted across protein-coding genes from 100 bp upstream of the transcription start site (TSS), through the scaled gene body, to 200 bp downstream of the transcription termination site (TTS). The solid red and black lines represent SCC1-depleted cells and their wild-type control respectively, and shaded regions indicate 95% confidence intervals. Vertical dashed lines indicate the TSS and TTS. (E–F) Cumulative distribution function (CDF) plots of gene-level pausing index (PI) values in SCC1-depleted cells and the wild-type controls at 30 min (E) and 60 min (F), respectively. The pausing index (PI) was calculated for each expressed gene as the ratio of spike-in-normalised RNAPII signal within a 150 bp window downstream of the annotated TSS to the signal across the gene body (TSS+200 bp to TES). Genes shorter than 500 bp were excluded. Statistical differences between distributions were assessed using a two-sample Kolmogorov–Smirnov (KS) test, with the corresponding P values indicated in each panel. (G–H) Genome-wide metagene profiles of nascent transcription following BRN1 depletion relative to its wild-type at 30 min (G) and 60 min (H) after release from G1 arrest. Profiles are plotted as in (C–D), with blue and black lines representing BRN1-depleted cells and wild-type controls, respectively. (I–J) Cumulative distribution function (CDF) plots of gene-level pausing index (PI) values in BRN1-depleted cells and the wild-type controls at 30 min (I) and 60 min (J), respectively. Statistical differences between the PI distributions were assessed using a two-sample KS test, with P values indicated in each panel. (K) Scatter plot showing correlation between changes in promoter-proximal pausing and steady-state RNA expression following cohesin depletion at 60 min. Each point represents an individual gene, with PI log2 fold change relative to wild type plotted on the x-axis and RNA-seq log2 fold change on the y-axis. Genes significantly upregulated by RNA-seq are shown in red, significantly downregulated genes in blue, and non-significant genes in grey. The dashed regression line in grey indicates the overall relationship between PI and RNA expression changes. Spearman correlation analysis revealed little to no association between changes in PI and steady-state RNA expression (r = 0.02, P = 0.27). (L) Distribution of PI changes for ribosomal protein (RP) genes following loss of SCC1 and Brn1 at 60min after release from G1 arrest. PI log2 fold changes were calculated relative to the corresponding wild-type control. Violin plots show the distribution of PI changes, with embedded box plots indicating the median and interquartile range. The dashed horizontal line at zero represents no change relative to wild type.

To further understand the extent of condensin or cohesin loss on promoter-proximal pausing, we quantified the fraction of genes that exhibited significant increase or decrease in the pausing index based on log2FC>0.5 across the time points tested. We observed that condensin loss predominantly resulted in the increase in promoter pausing of 13-17% genes whereas only 4-9% genes exhibited reduced pausing (Supplemental Fig 5). On the other hand, cohesin depletion produced a much larger fraction of genes that showed altered pausing with 20-25% of genes showing decreased pausing and 19-22% showing increased pausing after release from G1 arrest (Supplemental Fig 5). Comparison of genes exhibiting significant changes in the pausing index (PI log2FC > 0.5) following cohesin depletion with the differentially expressed genes identified by RNA-seq (log2FC >1, FDR< 0.05), showed only 10% overlap (Figure 5B). A similar effect was seen upon condensin depletion, as we observed nearly 99% of genes with pausing defects showed no corresponding change in the steady state mRNA level (Figure 6B). Therefore, changes in promoter-proximal pausing are largely uncoupled from changes in stable mRNA levels (Figure 6K).

## Discussion

Condensin and cohesin are universally conserved, ATP-dependent ring-shaped complexes that are important for sister chromatid cohesion, chromosome condensation, DNA repair, and most importantly for three-dimensional genome organization (Nasmyth and Haering 2009; Wood et al. 2010; Hoencamp and Rowland 2023). Given their roles in chromatin architecture, one might expect that they would play key roles in transcriptional regulation. However, previous studies have found that inactivation or depletion of condensin has little impact on transcription, with the exception that a specialized condensin complex is key for sex chromosome dosage compensation in *C. elegans*. Our studies here, using a combination of both RNA-seq and NET-seq, largely agree with these earlier studies, and we have expanded those analyses to an entire, synchronous cell cycle. Although work in mammalian cells also indicates that cohesin does not contribute significantly to transcription, both our study here and previous work indicates that cohesin impacts expression of a considerable number of yeast genes. In the majority of cases, cohesin exerts a small inhibitory effect on gene expression, consistent with a role for cohesin-dependent loop structures. Indeed, a significant correlation was observed between regulated genes and cohesin occupancy.

In eukaryotic cells, mRNA synthesis rates are scaled to both DNA content and cell size. During S phase, chromosome number duplicates, but mRNA synthesis rates do not show a corresponding increase until cell size increases in G2. Furthermore, live cell imaging studies in mammalian cells demonstrated that gene copies on both sister chromatids are repressed ∼2-fold soon after replication fork passage. This gene dosage buffering of gene expression is believed to prevent transient changes in protein abundance that might disrupt cell fitness. The mechanism(s) that control repression of newly replicated genes is not clear, but it seems likely that some feature of newly replicated chromatin is responsible. One attractive model is that the loading of additional cohesin rings at replication forks and/or the cohesion of sister chromatids is required for gene dosage buffering. Alternatively, given that a specialized condensin complex is required for X chromosome gene dosage buffering in *C. elegans*, perhaps condensin plays this role at all chromosomes during each S phase. Our study has now tested these models directly, and our data conclusively indicates that neither cohesin nor condensin plays a role in gene dosage buffering during S phase. In the case of cohesin, we used both depletion of cohesin by inducible TEV cleavage, as well as conditional disruption of the replication-associated cohesin stabilizing factor, the Eco1 acetyltransferase. Thus, the mechanism for how newly replicated genes is repressed remains a mystery.

One of the more interesting observations from our study is that cohesin and condensin affect promoter-proximal pausing in an antagonistic manner. Whereas cohesin depletion generally reduced pausing genome-wide, condensin depletion produced an increase in promoter-proximal pausing. These opposing results further suggest that although both structural proteins belong to the SMC superfamily, they regulate RNA polymerase II through distinct mechanisms. Recent work in mammalian cells demonstrated that acute depletion of cohesin decreases promoter-proximal pausing by increasing recruitment of the super-elongation complex, thereby accelerating pause release without any major impact on steady-state RNA abundance (Tei et al. 2026, 2024) . Interestingly, our genome-wide NET-seq data in budding yeast are highly consistent with this model, despite the considerable evolutionary distance between the yeast and mammalian cells, suggesting that the regulation of pause release may be a conserved transcriptional function of cohesin.

An important observation from our analysis is that the promoter-proximal pausing is not same across all the gene classes. For instance, genome-wide cumulative distribution analysis revealed significant shift in the pausing index, and similar trends were observed within the ribosomal protein genes, one of the most actively transcribed gene classes in budding yeast (Bose et al. 2012). Ribosomal protein genes exhibited reduced pausing upon cohesin loss, while they remain largely unaffected by condensin loss, suggesting that these highly transcribed genes may be particularly dependent on cohesin-mediated regulation of promoter-proximal transcription. Because RP genes account for a substantial fraction of total RNA polymerase II activity, even small alteration in the pausing at these gene loci may have important repercussions for global transcriptional dynamics.

Despite these major alterations in the promoter proximal pausing upon condensin or cohesin loss, these changes did not affect steady-state RNA abundance. Correlation analysis between the pausing index and the RNA’s log2 fold change of the gene expression data revealed weak correlation, indicating that majority of the genes exhibiting altered pausing were not differentially expressed. These observations further suggest that promoter proximal pausing alone is a poor indicator of mature mRNA output. Similar conclusions have emerged from previous studies in mammalian cells, where alterations in the pause release frequently produce very little effect on steady-state transcription, probably because other regulatory steps may compensate for the altered transcriptional dynamics (Sheridan et al. 2019; Tei et al. 2026). Therefore, we surmise that, rather than being a direct determinant of RNA accumulation, promoter proximal pausing may serve to function to regulate the timing and coordination of RNA Pol II accumulation and productive elongation. Overall, our findings support a model in which both SMC complexes cohesin and condensin act as opposing modulators of RNA Pol II dynamics. Moreover, these kinetic effects seem to be largely buffered before they affect steady-state mRNA abundance, emphasizing that RNA polymerase and mature gene expression represent related but mechanistically distinct layers of gene expression regulation.

In conclusion, our data present a new framework for understanding how genome architecture proteins regulate transcription kinetics in *Saccharomyces cerevisiae*, and open further avenues to explore mechanisms in the context of human SMC complex disorders.

## Methods

### Strains and media

All the yeast strains (Supplementary table) used in this study were grown at 30 °C in glucose rich yeast extract–peptone–dextrose (YPD) medium. YPLGg medium containing 2% lactate, 3% glycerol and 0.05% glucose was used for TEV-cleavage induction, by addition of galactose (final concentration of 2%). The cells were grown in YPLGg media overnight to the OD=0.4-0.6. Alpha-factor (1 μM) was added in the cells for 1hr. After 1hr, the cells were pelleted, and resuspended in YEP medium with 2% galactose and alpha-factor (1 μM) for another 1.5h. The cells at this stage were G1-arrested. They were pelleted and washed 3 times with water and resuspended in YEP media containing 2% galactose and 300ug/ml pronase. Eco1-FRB strains were grown in YPD medium and rapamycin (8 μg/ml) was added during G1 arrest and release.

### RNA-seq

For RNA-seq, cells were arrested in G1-phase as described above and were collected. Later the cells were released in S-phase and collected 20min after release and 10min thereafter until 90min. Cells collected at each time point were spiked with *S. pombe* at a 1:6 ratio. Cells were pelleted and frozen down in liquid nitrogen and stored at -80C for further processing. Total RNA was isolated using hot acid phenol extraction method. Strand-specific RNA-seq libraries were prepared as described previously with a *S. pombe* spike-in for normalization (Feldman and Peterson 2019; Topal et al. 2019). Following hot phenol RNA extraction and ethanol precipitation, RNA was further purified with RNAeasy miniprep kit, DNA was digested, and then rRNA was removed using RiboZero magnetic beads from 3 µg of RNA. Three biological replicates for both Condensin (Brn1) and Cohesin (Scc11) mutants and their corresponding WT, two biological repeats for Eco1-FRB were then prepared as described by <u>(Zhang et al.</u> <u>2012)</u> and sequenced using 75bp single-end sequencing on an in-house Illumina NextSeq 500.

### NET-seq

For NET-seq, cells were arrested in G1 and released into S-phase. Only G1-arrest, 30min, 60min and 90min after release samples were collected. As previously described, we implemented a 1:10 *S. pombe* spike-in, which contained a Flag-tagged Rpd3 subunit (JY741), to normalize NET-seq reads (Feldman and Peterson 2019; Topal et al. 2019). NET-seq libraries were prepared as described in(Churchman and Weissman 2011, 2012) for two biological replicates for each Brn1 and SCC1 mutant and their corresponding mutant. Overnight primary cultures were diluted to OD 0.2 in 2.2 L of YPLGg media and allowed to grow overnight at 30oC. Once cultures reached OD 0.45, cells were treated for 1h alpha-factor (1:5000), followed by changing media to YPD with 2% galactose and alpha factor (1:5000) for another 1.5h. Cells at this stage were G1-arrested and collected. Cells were washed and released into the S-phase with galactose and pronase and collected at 30min, 60min and 90min. *S. pombe* was added as a spike-in. RNA Pol II IP, RNA purification, and library construction were carried out as described(Churchman and Weissman 2012); 3′ end sequencing was performed on an Illumina NextSeq 500 with a read length of 75 bp.

### RNA-seq data preprocessing and normalization

FASTQ files from single end libraries were uploaded and analyzed using the Galaxy web platform(Galaxy Community 2026). Illumina adapter sequence was trimmed from the 3′ end. Reads were first aligned using Bowtie2(Langmead and Salzberg 2012; Langmead et al. 2009) to *Saccharomyces cerevisiae* rRNA, tRNA, and RDN sequences to remove contaminating reads. Unaligned reads were filtered out and were then aligned to a combined version of the *S. cerevisiae* genome (*SacCer3*, SGD) and a S. pombe genome (ASM294v.2, PomBase) with TopHat2(Kim et al. 2013) allowing up to two mismatches. The reads were separated by their respective genomes with SAMtools (Li et al. 2009), and only uniquely mapped reads were used for further downstream analyses. To compare the RNA expression between mutants and their corresponding WT, HTseq 0.9.1 (Anders et al. 2015) was used to count the number of reads aligned to each of the respective genomes. The annotation file for the S. cerevisiae genome was generated from the Xu et al. dataset (Xu et al. 2009), and the S. pombe annotation file was obtained from PomBase. Using the total pombe read counts for each time point, the scaling factor was calculated by dividing the total number of reads by a constant c (here c=100000). That Scaling factor was then used to normalise S. cerevisiae reads count across the time points. Differential expression analysis was performed using edgeR (Robinson et al. 2010) between WT and mutant across all time points.

### NET-seq data preprocessing and normalization

NET-seq reads were processed and aligned as follows using the Galaxy web platform(Galaxy Community 2026). The adapter sequence was (ATCTCGTATGCCGTCTTCTGCTTG) removed and the random hexamer sequence was removed from the 5′ end. To ensure read quality FASTQ Quality Timmer was used to trim the 3′ ends of the reads by sliding window(Blankenberg et al. 2010) with a window size of 10 and a step size of 5. The reads were further trimmed until the aggregate score was greater than or equal to 21. Reads were first aligned using Bowtie2(Langmead and Salzberg 2012; Langmead et al. 2009) to a combined FASTA file of S. cerevisiae and S. pombe rRNA, tRNA, and RDN sequences to remove contaminating reads. Unaligned reads were separated and filtered out. These filter reads were then aligned to a combined version of the S. cerevisiae genome (SacCer3, SGD) and the S. pombe genome (ASM294v.2, PomBase) with TopHat2(Kim et al. 2013), allowing up to three mismatches. The reads were separated by their respective genomes with SAMtools(Li et al. 2009), and only uniquely mapped reads were retained for further downstream analyses. Libraries were normalized by scaling the uniquely mapped S. pombe reads to 100,000 reads similar to RNA-seq data. For normalisation, the total pombe read counts for each time point were used to calculate the scaling factor by dividing the total number of pombe reads at each time point by a constant c (here c=100000). That Scaling factor was then used to normalise S. cerevisiae reads count across the time points. Finally, only the 5’ end of the sequencing read, which corresponds to the 3′ end of the nascent RNA was recorded and used for downstream analyses. TSS and TTS annotation was obtained from ref. (Xu et al. 2009) Read counts for genes and noncoding regions were obtained by summing normalized base pair reads over the region of interest. For average profiles, BAM files of biological replicates were merged and processed as above, and only genes longer than 500 bp were analyzed. Genes were scaled to 500 bp, and samples were scored in 1 bp bins using the deepTools program(Ramírez et al. 2016). Reads were analyzed as in ref. (Harlen et al. 2016)

### Flow cytometry

To check for the cell cycle, samples were collected at respective time points at an OD600 of 0.6–0.8. After spinning down cells, they were suspended in 70% ethanol for overnight incubation at 4 °C. Following day, cells were sonicated once at setting 3 for 5 s (Sonic Dismembrator 550, Fisher Scientific). The pellet was washed in distilled water and then resuspended in 50 mM Tris (pH 8.0). Then the cells were incubated in RNase A (10 mg/ml) at 37 °C for 2–3 h. Cells were spun down and the pellet was resuspended in 50 mM Tris (pH 7.5). After resuspending, cells were incubated in Proteinase K (2 mg/ml) at 50 °C for 1 h. Then, they were resuspended in FACS buffer (200 mM Tris-HCl (pH 7.5), 200 mM NaCl, 78 mM MgCl2). Cells were incubated with 1× Sytox Green atleast for 10min before analysing in BD FACSDiva Software and analyzing in Flowjo v10.6.0.

### Western Blot

WT, Brn1 and Scc11 mutant cells were grown to an OD of 0.45 and treated for 2.5hour with α-factor. These cells were arrested in G1-phase and collected. Cells were then released in S-phase as described above and collected at respective time points. Cells were centrifuged and resuspended with equal parts 1X SDS sample buffer and glass beads. Cells were vortexed for 1 min then placed on ice for 1 minute for a total of 6 times. Each sample was boiled for 5 minutes at 95C and electrophoresed on a 12% SDS-PAGE. Gel was transferred to PVDF membrane (Millipore IPFL 00010), blocked with 10% milk, and probed overnight with 1:1500 anti-HA antibody (Abcam X) followed by secondary antibody. Blots were imaged and quantified using Image Lab version 6.1.

### Data Sharing

All time-course RNA-seq and NET-seq generated in this study will be made publicly available upon the final acceptance of this manuscript.

### Funder Information Declared

The work was supported by an NIH grant to C.L.P., NIGMS R35 GM122519.

## Authors Contributions

CSM and CLP conceptualized the project. CSM and SA performed the experiments for the collection and processing of RNA seq and NET-seq samples of different time points. CSM analysed the RNA-seq and NET-seq data. CSM and CLP discussed the results and wrote the manuscript. All authors read and approved the manuscript.

## Notes

### Competing Interest Statement

The authors have declared no competing interest.

### Funding

- National Institute of General Medical Sciences: R35GM122519

## References

1. Anders S, Pyl PT, Huber W. 2015. HTSeq--a Python framework to work with high-throughput sequencing data. Bioinformatics 31: 166–169.

2. Bar-Ziv R, Voichek Y, Barkai N. 2016. Dealing with Gene-Dosage Imbalance during S Phase. Trends Genet 32: 717–723.

3. Blankenberg D, Gordon A, Von Kuster G, Coraor N, Taylor J, Nekrutenko A, Galaxy Team. 2010. Manipulation of FASTQ data with Galaxy. Bioinformatics 26: 1783–1785.

4. Bose T, Lee KK, Lu S, Xu B, Harris B, Slaughter B, Unruh J, Garrett A, McDowell W, Box A, et al. 2012. Cohesin proteins promote ribosomal RNA production and protein translation in yeast and human cells. PLoS Genet 8: e1002749.

5. Churchman LS, Weissman JS. 2011. Nascent transcript sequencing visualizes transcription at nucleotide resolution. Nature 469: 368–373.

6. Churchman LS, Weissman JS. 2012. Native elongating transcript sequencing (NET-seq). Curr Protoc Mol Biol **Chapter 4**: Unit 4.14.1-17.

7. Clift D, Bizzari F, Marston AL. 2009. Shugoshin prevents cohesin cleavage by PP2A(Cdc55)-dependent inhibition of separase. Genes Dev 23: 766–780.

8. Costantino L, Hsieh T-HS, Lamothe R, Darzacq X, Koshland D. 2020. Cohesin residency determines chromatin loop patterns. Elife 9: e59889.

9. Cuylen S, Metz J, Haering CH. 2011. Condensin structures chromosomal DNA through topological links. Nat Struct Mol Biol 18: 894–901.

10. Dixon JR, Selvaraj S, Yue F, Kim A, Li Y, Shen Y, Hu M, Liu JS, Ren B. 2012. Topological domains in mammalian genomes identified by analysis of chromatin interactions. Nature 485: 376–380.

11. Feldman JL, Peterson CL. 2019. Yeast sirtuin family members maintain transcription homeostasis to ensure genome stability. Cell Rep 27: 2978–2989.e5.

12. Galaxy Community. 2026. Galaxy for accessible, reproducible, and collaborative data analyses: 2026 update. Nucleic Acids Res 54: W105–W116.

13. Glynn EF, Megee PC, Yu H-G, Mistrot C, Unal E, Koshland DE, DeRisi JL, Gerton JL. 2004. Genome-wide mapping of the cohesin complex in the yeast Saccharomyces cerevisiae. PLoS Biol 2: E259.

14. Haeusler RA, Pratt-Hyatt M, Good PD, Gipson TA, Engelke DR. 2008. Clustering of yeast tRNA genes is mediated by specific association of condensin with tRNA gene transcription complexes. Genes Dev 22: 2204–2214.

15. Harlen KM, Trotta KL, Smith EE, Mosaheb MM, Fuchs SM, Churchman LS. 2016. Comprehensive RNA polymerase II interactomes reveal distinct and varied roles for each phospho-CTD residue. Cell Rep 15: 2147–2158.

16. Hirano T. 2006. At the heart of the chromosome: SMC proteins in action. Nat Rev Mol Cell Biol 7: 311–322.

17. Hirano T. 2012. Condensins: universal organizers of chromosomes with diverse functions. Genes Dev 26: 1659–1678.

18. Hirano T, Mitchison TJ. 1994. A heterodimeric coiled-coil protein required for mitotic chromosome condensation in vitro. Cell 79: 449–458.

19. Hoencamp C, Rowland BD. 2023. Genome control by SMC complexes. Nat Rev Mol Cell Biol 24: 633–650.

20. Iwasaki O, Tanizawa H, Kim K-D, Yokoyama Y, Corcoran CJ, Tanaka A, Skordalakes E, Showe LC, Noma K-I. 2015. Interaction between TBP and condensin drives the organization and faithful segregation of mitotic chromosomes. Mol Cell 59: 755–767.

21. Kagey MH, Newman JJ, Bilodeau S, Zhan Y, Orlando DA, van Berkum NL, Ebmeier CC, Goossens J, Rahl PB, Levine SS, et al. 2010. Mediator and cohesin connect gene expression and chromatin architecture. Nature 467: 430–435.

22. Kim D, Pertea G, Trapnell C, Pimentel H, Kelley R, Salzberg SL. 2013. TopHat2: accurate alignment of transcriptomes in the presence of insertions, deletions and gene fusions. Genome Biol 14: R36.

23. Kim J-H, Chae Y-S, Kim K-D. 2026. Transcription-coupled recruitment of SMC complexes in yeast. FEMS Yeast Res 26: foag056.

24. Langmead B, Salzberg SL. 2012. Fast gapped-read alignment with Bowtie 2. Nature methods 9: 357–359.

25. Langmead B, Trapnell C, Pop M, Salzberg SL. 2009. Ultrafast and memory-efficient alignment of short DNA sequences to the human genome. Genome Biol 10: R25.

26. Lengronne A, Katou Y, Mori S, Yokobayashi S, Kelly GP, Itoh T, Watanabe Y, Shirahige K, Uhlmann F. 2004. Cohesin relocation from sites of chromosomal loading to places of convergent transcription. Nature 430: 573–578.

27. Li H, Handsaker B, Wysoker A, Fennell T, Ruan J, Homer N, Marth G, Abecasis G, Durbin R, 1000 Genome Project Data Processing Subgroup. 2009. The Sequence Alignment/Map format and SAMtools. Bioinformatics 25: 2078–2079.

28. Mattingly M, Seidel C, Muñoz S, Hao Y, Zhang Y, Wen Z, Florens L, Uhlmann F, Gerton JL. 2022. Mediator recruits the cohesin loader Scc2 to RNA Pol II-transcribed genes and promotes sister chromatid cohesion. Curr Biol 32: 2884–2896.e6.

29. Maya-Miles D, Andújar E, Pérez-Alegre M, Murillo-Pineda M, Barrientos-Moreno M, Cabello-Lobato MJ, Gómez-Marín E, Morillo-Huesca M, Prado F. 2019. Crosstalk between chromatin structure, cohesin activity and transcription. Epigenetics Chromatin 12: 47.

30. Merkenschlager M, Nora EP. 2016. CTCF and cohesin in genome folding and transcriptional gene regulation. Annu Rev Genomics Hum Genet 17: 17–43.

31. Michaelis C, Ciosk R, Nasmyth K. 1997. Cohesins: chromosomal proteins that prevent premature separation of sister chromatids. Cell 91: 35–45.

32. Nasmyth K, Haering CH. 2009. Cohesin: its roles and mechanisms. Annu Rev Genet 43: 525–558.

33. Padovan-Merhar O, Nair GP, Biaesch AG, Mayer A, Scarfone S, Foley SW, Wu AR, Churchman LS, Singh A, Raj A. 2015. Single mammalian cells compensate for differences in cellular volume and DNA copy number through independent global transcriptional mechanisms. Mol Cell 58: 339–352.

34. Ramírez F, Ryan DP, Grüning B, Bhardwaj V, Kilpert F, Richter AS, Heyne S, Dündar F, Manke T. 2016. deepTools2: a next generation web server for deep-sequencing data analysis. Nucleic Acids Res 44: W160–5.

35. Rao SSP, Huntley MH, Durand NC, Stamenova EK, Bochkov ID, Robinson JT, Sanborn AL, Machol I, Omer AD, Lander ES, et al. 2014. A 3D map of the human genome at kilobase resolution reveals principles of chromatin looping. Cell 159: 1665–1680.

36. Rittenhouse NL, Dowen JM. 2024. Cohesin regulation and roles in chromosome structure and function. Curr Opin Genet Dev 85: 102159.

37. Robinson MD, McCarthy DJ, Smyth GK. 2010. edgeR: a Bioconductor package for differential expression analysis of digital gene expression data. Bioinformatics 26: 139–140.

38. Sheridan RM, Fong N, D’Alessandro A, Bentley DL. 2019. Widespread backtracking by RNA pol II is a major effector of gene activation, 5’ pause release, termination, and transcription elongation rate. Mol Cell 73: 107–118.e4.

39. Sutani T, Yuasa T, Tomonaga T, Dohmae N, Takio K, Yanagida M. 1999. Fission yeast condensin complex: essential roles of non-SMC subunits for condensation and Cdc2 phosphorylation of Cut3/SMC4. Genes Dev 13: 2271–2283.

40. Tei S, Bando M, Sakata T, Yoshimura A, Natsume T, Kanemaki MT, Sutani T, Shirahige K. 2026. Cohesin acts as a transcriptional gatekeeper by restraining pause-release to promote processive elongation. Nat Commun 17: 8487.

41. Tei S, Sakata T, Yoshimura A, Natsume T, Kanemaki M, Bando M, Shirahige K. 2024. Cohesin regulates promoter-proximal pausing of RNA Polymerase II by limiting recruitment of super elongation complex. *bioRxiv* 2024.03.15.584908. https://www.biorxiv.org/content/10.1101/2024.03.15.584908v1.abstract (Accessed July 5, 2026).

42. Topal S, Vasseur P, Radman-Livaja M, Peterson CL. 2019. Distinct transcriptional roles for Histone H3-K56 acetylation during the cell cycle in Yeast. Nat Commun 10: 4372.

43. Uhlmann F. 2016. SMC complexes: from DNA to chromosomes. Nat Rev Mol Cell Biol 17: 399–412.

44. Voichek Y, Bar-Ziv R, Barkai N. 2016. Expression homeostasis during DNA replication. Science 351: 1087–1090.

45. Voichek Y, Mittelman K, Gordon Y, Bar-Ziv R, Lifshitz Smit D, Shenhav R, Barkai N. 2018. Epigenetic control of expression homeostasis during replication is stabilized by the replication checkpoint. Mol Cell 70: 1121–1133.e9.

46. Wendt KS, Yoshida K, Itoh T, Bando M, Koch B, Schirghuber E, Tsutsumi S, Nagae G, Ishihara K, Mishiro T, et al. 2008. Cohesin mediates transcriptional insulation by CCCTC-binding factor. Nature 451: 796–801.

47. Wood AJ, Severson AF, Meyer BJ. 2010. Condensin and cohesin complexity: the expanding repertoire of functions. Nat Rev Genet 11: 391–404.

48. Xu Z, Wei W, Gagneur J, Perocchi F, Clauder-Münster S, Camblong J, Guffanti E, Stutz F, Huber W, Steinmetz LM. 2009. Bidirectional promoters generate pervasive transcription in yeast. Nature 457: 1033–1037.

49. Yunger S, Rosenfeld L, Garini Y, Shav-Tal Y. 2010. Single-allele analysis of transcription kinetics in living mammalian cells. Nat Methods 7: 631–633.

50. Zhang Z, Theurkauf WE, Weng Z, Zamore PD. 2012. Strand-specific libraries for high throughput RNA sequencing (RNA-Seq) prepared without poly(A) selection. Silence 3: 9.

51. Zuin J, Dixon JR, van der Reijden MIJA, Ye Z, Kolovos P, Brouwer RWW, van de Corput MPC, van de Werken HJG, Knoch TA, van IJcken WFJ, et al. 2014. Cohesin and CTCF differentially affect chromatin architecture and gene expression in human cells. Proc Natl Acad Sci U S A 111: 996–1001.

