## Supplemental figures and legends for "Cohesin and Condensin fine-tune RNA polymerase II dynamics to maintain transcriptional homeostasis in budding yeast"

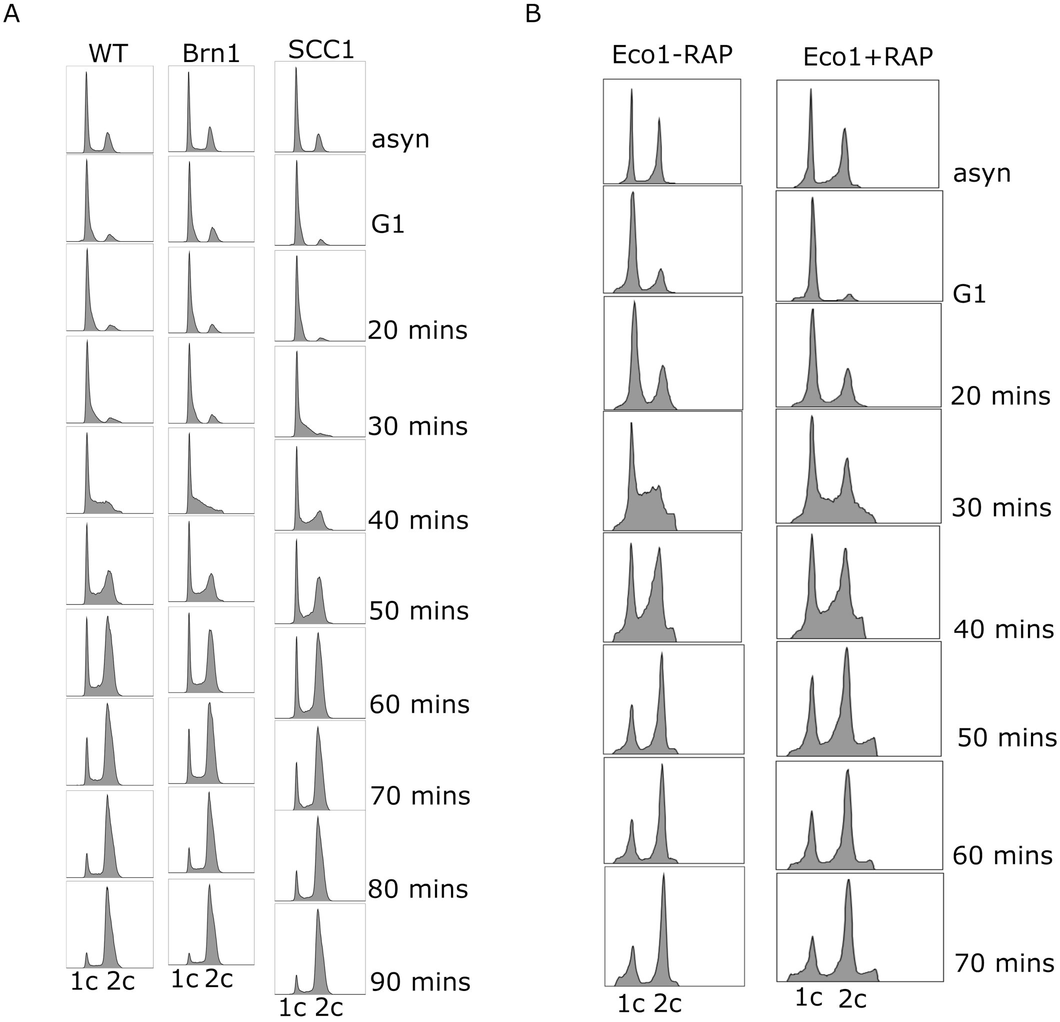


Supplemental Figure 1: (A) FACS analysis of WT, Condensin (Brn1) and Cohesin (SCC1) TEV cleaved mutant used for G1-arrested samples (α-factor). The FACS profile is shown for asynchronous and cells released from G1-phase, 20 min and every 10 min till 90 min. B) FACS analysis of Eco1 anchor away mutant, in the absence of Rapamycin (WT) and presence of rapamycin (Eco1-mutant) used for G1-arrested samples (α-factor). The FACS profile is shown for asynchronous and cells released from G1-phase, 20 min and every 10 min till 70 min

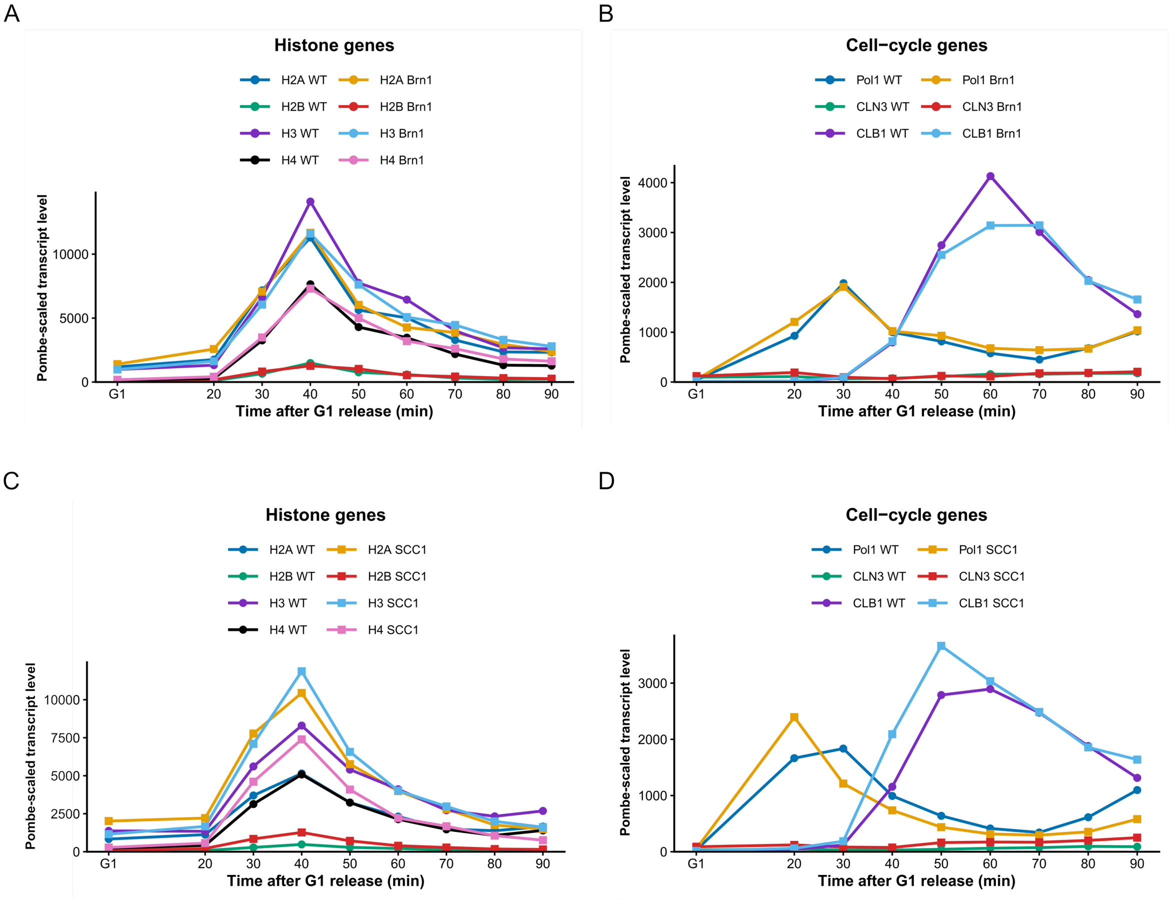


Supplemental Figure 2: (A-B) Plots showing normalized transcript levels of histone (A) and cell cycle (B) genes at different time points (G1, 20, 30, 40, 50, 60, 70, 80, 90 min) for wild type and Brn1 Tev- cleaved mutant. (C-D) Plots showing normalized transcript levels of histone (A) and cell cycle (B) genes at different time points (G1, 20, 30, 40, 50, 60, 70, 80, 90 min) for wild type and SCC1 Tev- cleaved mutant.

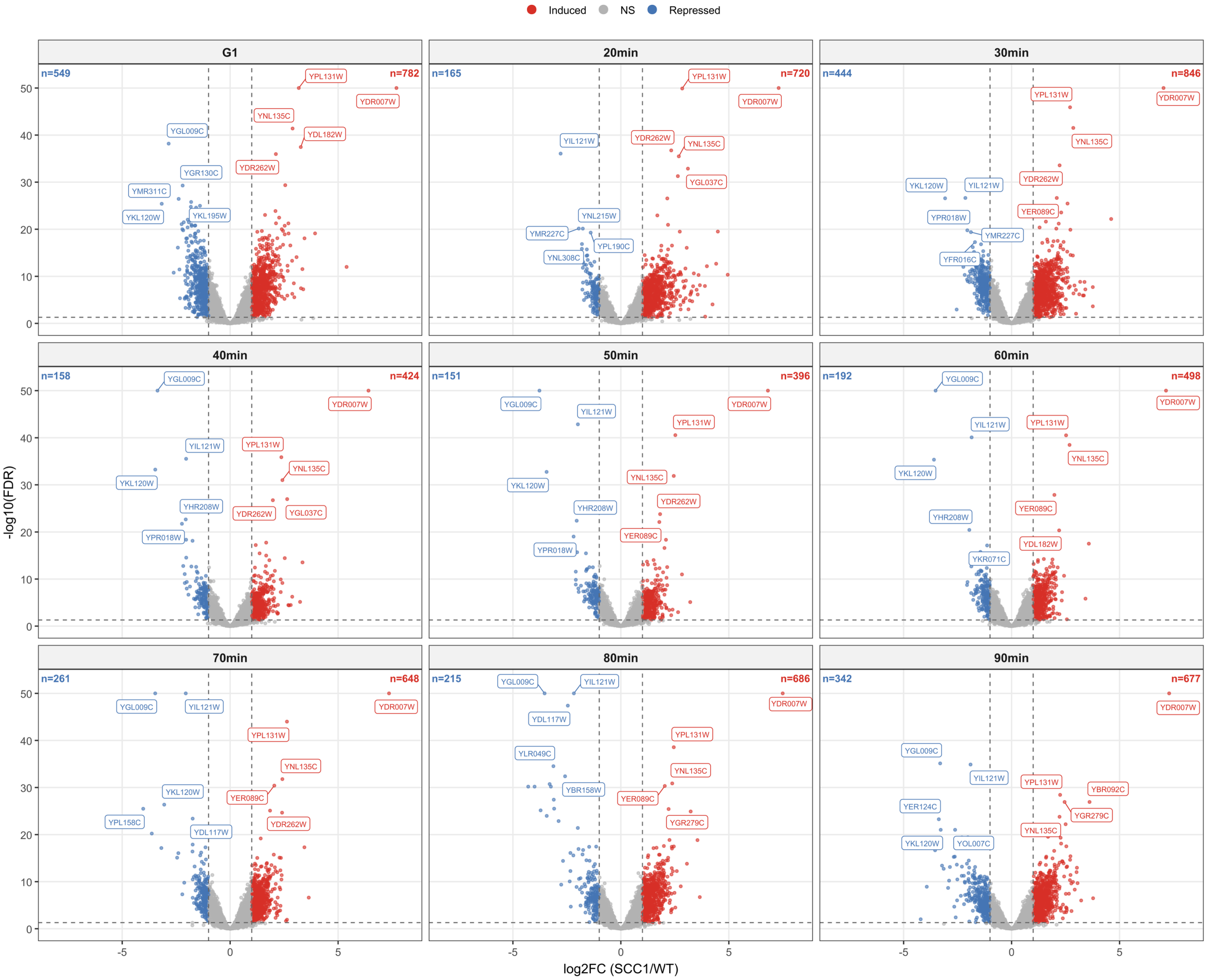


Supplementary Figure 3. Differential gene expression following cohesin depletion across the cell cycle. Volcano plots showing RNA-seq differential gene expression following SCC1 depletion relative to the wild-type control at G1 arrest and at the indicated time points after release from G1 arrest. Each point represents an individual gene. Significantly upregulated and downregulated genes are shown in red and blue, respectively, and non-significant genes are shown in grey. Differentially expressed genes were defined as FDR $< 0.05$ and $|\log_2 FC| \geq 1$. The numbers of upregulated and downregulated genes are indicated in each panel, and the top five significant genes in each direction are labeled.

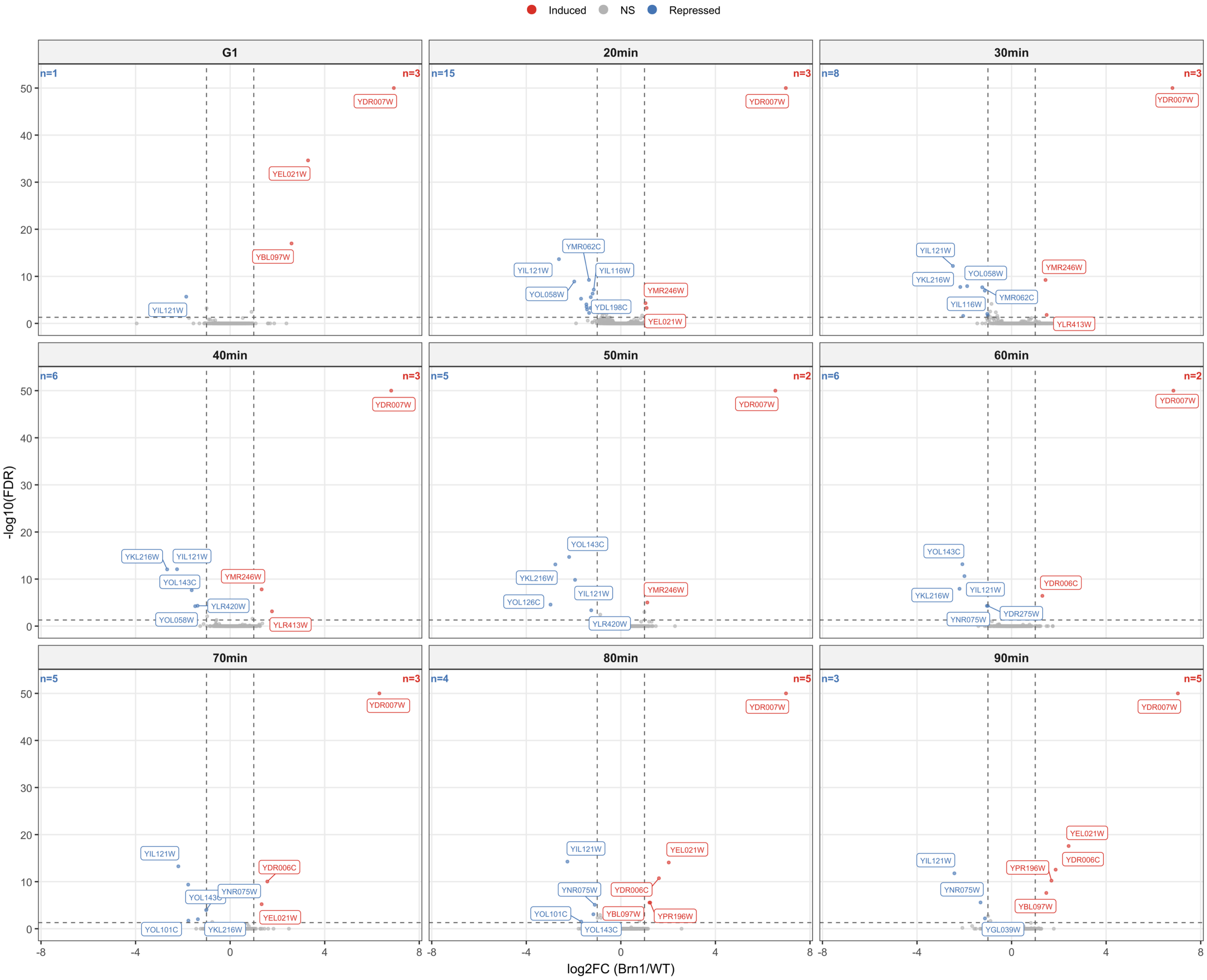


Supplementary Figure 4. Differential gene expression following condensin depletion across the cell cycle. Volcano plots showing RNA-seq differential gene expression following BRN1 depletion relative to the wild-type control at G1 arrest and at the indicated time points after release from G1 arrest. Differential expression thresholds, color coding and gene labeling are as described in Supplementary Figure 3.

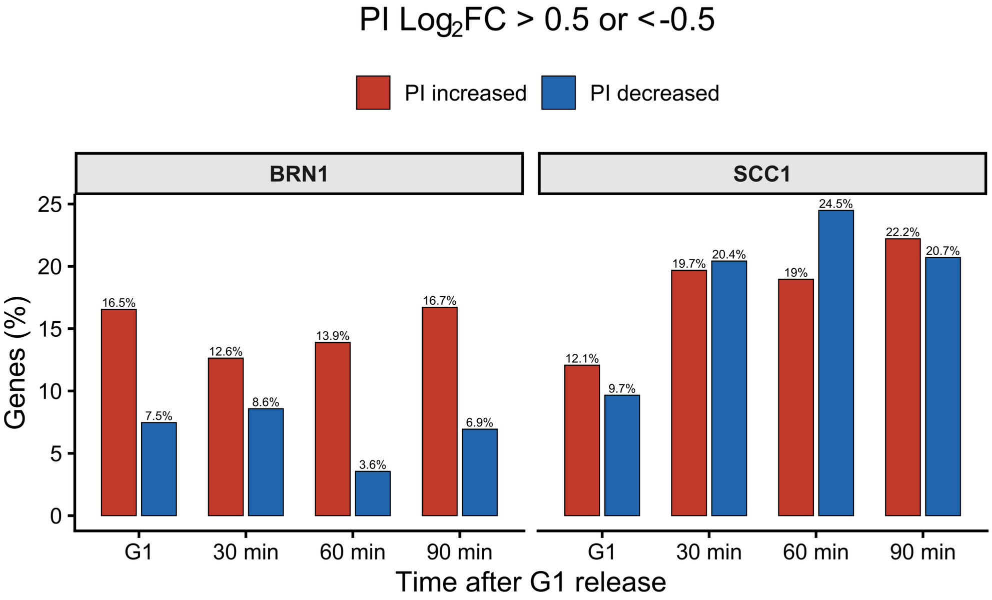


Supplemental Figure 5: Fraction of genes exhibiting increased or decreased PI following Brn1 or SCC1 loss across the cell-cycle time points. PI changes were calculated relative to the respective wild-type control at each time point. Genes with PI log2 fold change > 0.5 were classified as having increased PI, whereas genes with PI log2 fold change < −0.5 were classified as having decreased PI. Red bars indicate increased PI and blue bars indicate decreased PI; percentages above the bars indicate the fraction of genes in each category.

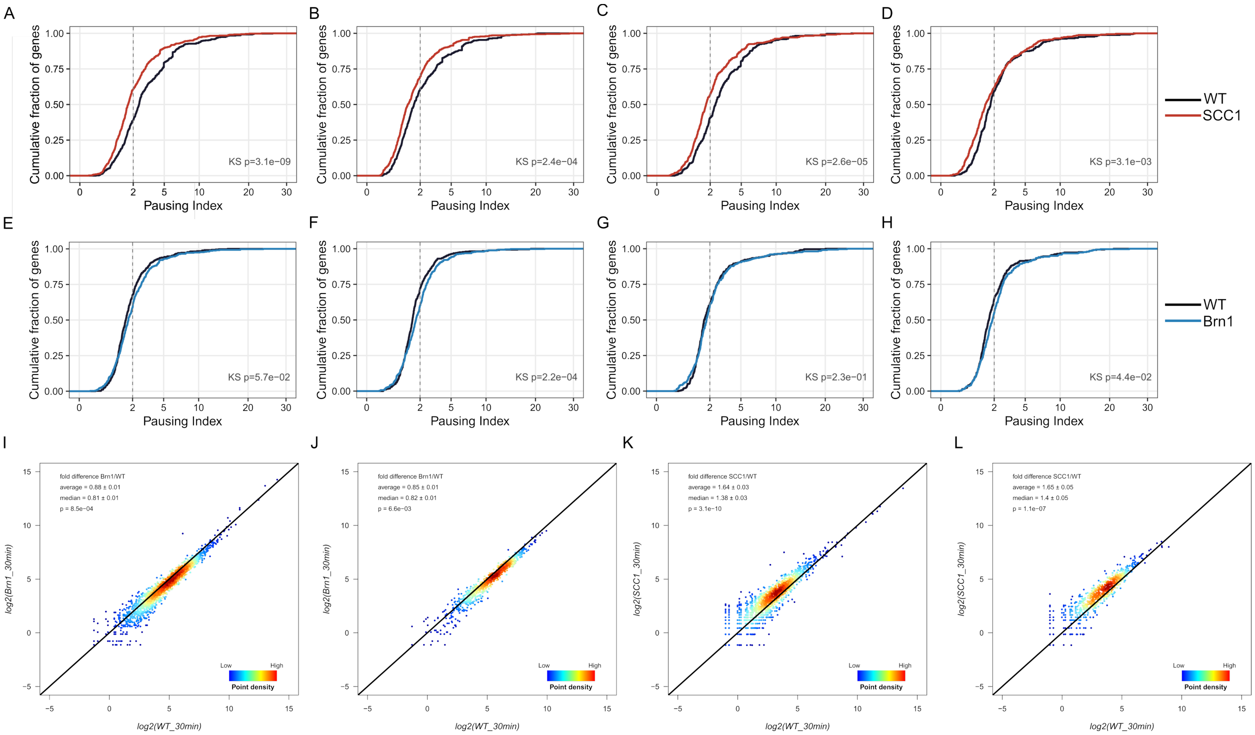


Supplemental Figure 6: Cohesin and condensin differentially influence RNA polymerase II pausing across non-coding transcription units.

(A–D) Cumulative distribution functions (CDFs) of pausing index (PI) values for Cryptic Unstable Transcripts (CUTs) following SCC1 depletion relative to its wild-type control at 30min (A) and 60min (B), and for stable unannotated transcripts (SUTs) at the corresponding time point 30min (C) and 60min (D). Black lines represent the wild-type and blue lines represent SCC1-depelted cells. Differences between cumulative distributions were assessed using a two-sample Kolmogorov–Smirnov (KS) test, with *P* values indicated in each panel.

(E–H) CDF plots of PI values for CUTs (E-F) and SUTs (G-H) following Brn11 depletion relative to the respective wild-type control at 30min (E &G) and 60min (F&H). Black lines represent the wild-type control and red lines represent Brn1-depleted cells. Differences between distributions were assessed using a two-sample KS test, with *P* values indicated in each panel.

(I–L) Density scatter plots comparing genome-wide NET-seq signal over CUTs and SUTs between mutant and wild-type cells at 30min after release from G1 arrest. The NET-seq transcriptional response over CUT (I) and SUTs (J) at 30min for Brn1 depletion compared to WT is shown. The NET-seq transcriptional response over CUT (K) and SUTs (L) at 30min for SCC1 depletion compared to WT is shown. Each point represents an individual non-coding transcription unit, with wild-type NET-seq signal plotted on the x-axis and mutant NET-seq signal on the y-axis. The black diagonal line represents equal transcriptional signal between mutant and wild-type conditions. Point color indicates local point density, ranging from low to high density.

Supplementary Table 1. List of strains used in this study

| Strain name | Genotype |
| --- | --- |
| CY2634 | MATa, ade2-1, leu2-3, ura3, trp1-1, his3-11,15, can1-100, GAL, psi+ Rpb3-Flag:NAT |
| CY2563 | W303 MATa his3-11, 15 leu2-3,112 trp1Δ ura3-1 ade2-1 can1-100 Rpb3-Flag:NAT |
| CY2633 | Mata scc1Δ::HIS3, leu2::Scc1-TEV268-HA::LEU2, trp1::10xGAL-NLS-9MYCTEVprotease-NLS2::TRP1 Rpb3-Flag:URA3 |
| CY2565 | MATa brn1::HIS3 ura3::BRN1(3xTEV622)-HA6::URA3 trp1::pGAL-NLS-myc9-TEVprotease-NLS2::TRP1 leu2-3 Rpb3-Flag:NAT |
| CY2498 | MATa tor1-1 fpr1::loxP-LEU2-loxP RPL13A-2x FKBP12:loxP BAR1Δ::HISG Rpb3-Flag:NAT Eco1-FRB:His |
| CY2570 | S.pombe JY741 h− ade6-M216 ura4-D18 leu1 Rpb3-Flag |
